# Circadian Regulation of Antimicrobial Activity in *Carica papaya* Leaf and Root Extracts: Optimizing Harvest Time for Enhanced Phytochemical Efficacy

**DOI:** 10.64898/2026.11.30.770229

**Authors:** Douki Edimo Prudence, Tako Djimefo Alex Kevin, Hzounda Jean Baptiste, Tonfack Tsana Perez Nelson, Mbosso Teinkela Jean Emmanuel, Nangang Watdjou Prestige, Seh Simon Merlin, Lehman leopold Gustave

## Abstract

**Aims:** This study investigated the time-of-day-dependent variations in the phytochemical composition and antimicrobial activity of aqueous and ethanolic extracts of *Carica papaya* leaves and roots, with the aim of identifying harvesting time associated with enhanced antimicrobial potential.

**Methods:** Plant materials were collected in the Littoral Region of Cameroon at four time points (00:00, 06:00, 12:00, and 18:00) and extracted by maceration. Phytochemical screening and quantitative determination of secondary metabolite classes were performed using standard colorimetric assays and spectrophotometric quantification methods. Antimicrobial activity was evaluated against *Escherichia coli, Shigella dysenteriae, Salmonella enterica, Staphylococcus aureus, Candida parapsilosis*, and *Candida albicans* using broth microdilution method to determine minimum inhibitory concentrations (MICs) and minimum microbicidal concentrations (MMCs).

**Results:** The phytochemical analyses revealed marked variations in secondary metabolite concentrations according to harvesting time, plant organ, and extraction solvent. Triterpene concentrations in ethanolic leaf extracts reached their maximum at 12:00 (357.5 µg Li/mg DW), while alkaloid levels in ethanolic root extracts peaked at the same time (4200 µg EQ/mg DW). Regarding antimicrobial activity, aqueous leaf extracts harvested at 00:00 showed particularly strong activity against *S. enterica* (MIC = 0.03 µg/ml), exceeding the while ethanolic leaf extracts collected at at the same time were most active against *Escherichia coli* (MIC = 0.25 µg/ml). in addition, aqueous root extracts harvested at 00:00 and 12:00 exhibited notable antifungal activity against *Candida albicans* with MICs of 1 and 2 µg/ml, respectively. These values were comparable to that of fluconazole.

**Conclusions:** harvest time influences papaya’s phytochemical composition and antimicrobial potential.

**Impact statement:** This study shows that the phytochemical profile and in vitro antimicrobial activity of extracts from *Carica papaya* leaves and roots vary depending on the time of harvest, the plant organ, and the extraction solvent. The findings highlight specific combinations involving harvest time and extract type that warrant further investigation. They may also help in designing more reproducible studies on plant-based antimicrobial preparations. However, this work is based on in vitro tests and samples collected at four different times throughout a single day; it does not demonstrate clinical efficacy, nor does it establish regulation by an endogenous circadian clock.

## 1. Introduction

The growing global burden of infectious diseases, coupled with the rapid emergence and spread of antimicrobial resistance (AMR), has renewed interest in alternative therapeutic strategies (Kuete, 2010). Bacterial pathogens such as *Escherichia coli, Salmonella enterica*, and *Staphylococcus aureus*, as well as fungal pathogens such as *Candida albicans*, are increasingly exhibiting resistance to conventional antimicrobial agents, thereby compromising the effectiveness of standard treatments (Kuete & Efferth, 2010). In this context, medicinal plants have historically served as important sources of bioactive compounds, and their ethnopharmacological use remains deeply rooted in many traditional healthcare systems, particularly in sub-Saharan Africa (Demgne et al., 2022). Cameroon, with its rich biodiversity and extensive ethnobotanical knowledge, represents a promising source of plant species with documented antimicrobial properties (Nyemb et al., 2025). Among these species, *Carica papaya* L. (Caricaceae) is widely used in Cameroonian traditional medicine to manage diarrheal diseases, parasitic infections, candidiasis, and various skin conditions (Lim, 2012).

The therapeutic potential of *Carica papaya* is attributed to its diverse array of secondary metabolites, including alkaloids, flavonoids, tannins, saponins, and triterpenes, which have been associated with antimicrobial, antioxidant, and anti-inflammatory activities (Callixte, 2020). However, the levels of these bioactive compounds are not constant but are influenced by various environmental and physiological factors, including diurnal and seasonal variations (Macêdo et al., 2020). The circadian rhythm, an endogenous biological timing system that regulates physiological processes over a 24-hour cycle, has been shown to influence the biosynthesis and accumulation of secondary metabolites in plants (Youssef, 2017). Despite this evidence, the extent to which harvesting time influences the antimicrobial potency of *Carica papaya* extracts has not been systematically investigated.

The present study aimed to address this knowledge gap by investigating the circadian variation in the antimicrobial activity of aqueous and ethanolic extracts obtained from the leaves and roots of *Carica papaya*. We hypothesized that the level of key secondary metabolites, and consequently the antimicrobial activity of extracts, would vary according to the time of harvesting, potentially revealing specific harvesting windows associated with enhanced biological activity. The primary objective was to evaluate the phytochemical composition and antimicrobial activity of extracts prepared from plant material harvested at four different time points (00:00, 06:00, 12:00, and 18:00) against a panel of clinically relevant bacterial and fungal pathogens.

The novelty of this study lies in its systematic integration of circadian consideration into the ethnopharmacological evaluation of *Carica papaya*, with the aim of establishing a quantitative relationship between harvesting times and antimicrobial activity. By identifying harvesting times associated with enhanced activity, particularly 00:00 for leaf extracts against *Salmonella enterica* and 00:00 and 12:00 for root extracts against *Candida albicans,* this study provides potentially valuable insights for the optimization of medicinal plant harvesting and the development of standardized herbal preparations. Furthermore, the comparative evaluation of aqueous and ethanolic extracts provides insights into the influence of extraction solvents on phytochemical composition and antimicrobial activity.

## 2. Materials and Methods

The experimental work was carried out between August 2024 and January 2025 at the Laboratory of Microbiology and Pharmacology of the University of Douala, Cameroon. The methodology comprised four main stages: plant collection and authentication, extract preparation, phytochemical screening, and antimicrobial susceptibility testing. Each of these procedures is detailed in the following subsections.

### 2.1 Plant Material Collection and Authentication

Fresh leaves and roots of *Carica papaya* L. were collected from the Agrotech Garden in the Littoral Region of Cameroon (coordinates: 4°03′N, 9°42′E). To assess circadian variation, harvesting was carried out at four specific time points: midnight (00:00), dawn (06:00), noon (12:00), and dusk (18:00). All collections took place on a single day under clear weather conditions to reduce confounding environmental effects. The species was authenticated at the National Herbarium of Cameroon in Yaoundé, where a voucher specimen was deposited under the reference number HNC/37852. Immediately following harvest, leaves and roots were separated, thoroughly washed under running tap water to eliminate soil and debris, and then rinsed with distilled water. The cleaned plant material was cut into small fragments (approximately 2–3 cm) and air-dried at ambient temperature (25 ± 2°C) in a well-ventilated area, protected from direct sunlight, for approximately fifteen days until a constant weight was achieved. The dried samples were subsequently ground into a fine powder using an electric grinder (Model A11, IKA, Germany) and stored in airtight glass containers at 4°C pending further analysis.

### 2.2 Preparation of Aqueous and Ethanolic Extracts

Extraction was performed using maceration, a conventional technique for isolating bioactive compounds from plant tissues. For ethanolic extracts, 100 g of powdered plant material was macerated in 500 mL of 95 % ethanol (Sigma-Aldrich, USA) within a sealed glass vessel at ambient temperature (25 ± 2 °C) for 72 hours, with intermittent stirring using a glass rod every 6 hours. The mixture was subsequently filtered through a double layer of cotton gauze, followed by Whatman No. 1 filter paper (pore size 11 µm). The filtrate was concentrated under reduced pressure using a rotary evaporator (Rotavapor R-210, Büchi, Switzerland) at 45 °C and 175 mbar. The resulting crude ethanolic extract was transferred to a pre-weighed glass vial and dried to constant weight in a vacuum desiccator.

For aqueous extracts, 100 g of powdered plant material was macerated in 500 mL of sterile distilled water at room temperature for 48 hours, with gentle agitation every 4 hours. To maximize extraction efficiency, the maceration process was repeated three times with fresh solvent each cycle. After each cycle, the mixture was filtered through cotton gauze and Whatman No. 1 filter paper. The combined filtrates were then dried in a forced-air oven (Memmert, Germany) at 45 °C until a constant weight was achieved.The extraction yield for each extract was calculated as the percentage of dry extract mass relative to the initial dry plant mass, using the following equation:

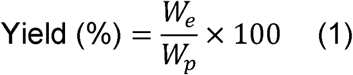

where *W_e_* is the mass of the dried extract (in grams) and *W_p_* is the mass of the initial dried plant powder (in grams). All extracts were stored in airtight, light-protected glass vials at 4°C until further use.

### 2.3 Phytochemical Screening

Qualitative phytochemical screening was carried out using standard colorimetric assays to identify the presence of major secondary metabolite classes, including alkaloids, flavonoids, phenols, tannins, saponins, sterols, triterpenes, and coumarins. The tests followed established protocols [12]. Briefly, alkaloids were detected using Dragendorff’s reagent, which yields an orange-red precipitate. Flavonoids were identified via the Shinoda test, where the addition of magnesium turnings and concentrated hydrochloric acid produces a pink or red coloration. Phenols and tannins were detected using ferric chloride (FeCl₃), which generates a blue-black or green-black coloration. Saponins were identified by the formation of a persistent froth upon vigorous shaking. Sterols and triterpenes were detected using the Liebermann-Burchard test, which produces a blue-green (sterols) or pink-red (triterpenes) coloration. Coumarins were detected by the appearance of yellow fluorescence under ultraviolet light after treatment with sodium hydroxide.

Quantitative determination of total alkaloids, triterpenes, flavonoids, polyphenols, and tannins was performed using spectrophotometric techniques. Total alkaloid content was quantified using the bromocresol green method and expressed as micrograms of quinine equivalents per milligram of dry matter (µg EQ/mg MS). Total triterpene content was assessed via the vanillin-sulfuric acid method and reported as micrograms of lupeol equivalents per milligram of dry matter (µg Li/mg MS). Total flavonoid content was determined using the aluminum chloride colorimetric method, with results expressed as micrograms of quercetin equivalents per milligram of dry matter (µg EQ/mg MS). Total polyphenol content was measured employing the Folin-Ciocalteu reagent method, expressed as micrograms of gallic acid equivalents per milligram of dry matter (µg EAG/mg MS). Total tannin content was quantified using the vanillin-hydrochloric acid method and expressed as micrograms of tannic acid equivalents per milligram of dry matter (µg EAT/mg MS). All spectrophotometric readings were performed using a UV-Vis spectrophotometer (UV-1800, Shimadzu, Japan) at the appropriate wavelengths.

### 2.4 Antimicrobial Activity Assessment

The antimicrobial activity of the extracts was assessed against a panel of four bacterial and two fungal strains. The bacterial strains comprised *Escherichia coli* (ATCC 25922), *Shigella dysenteriae* (ATCC 13313), *Salmonella enterica* (ATCC 14028), and *Staphylococcus aureus* (ATCC 25923). The fungal strains were *Candida parapsilosis* (ATCC 22019) and *Candida albicans* (ATCC 90028). All microbial strains, obtained from the American Type Culture Collection (ATCC), were maintained on Mueller-Hinton agar (MHA) for bacteria and Sabouraud dextrose agar (SDA) for fungi at 4 °C.

Minimum inhibitory concentrations (MIC) were determined using the broth microdilution method in 96-well microtiter plates, following the guidelines of the European Committee on Antimicrobial Susceptibility Testing (EUCAST) [13]. Stock solutions of each extract were prepared in dimethyl sulfoxide (DMSO) at 2 mg/mL and then serially diluted twofold in Mueller-Hinton broth (MHB) for bacteria or RPMI-1640 medium (buffered with MOPS, pH 7.0) for fungi, yielding a concentration range of 2 µg/mL to 0.03125 µg/mL. Each well received 100 µL of the diluted extract, followed by 100 µL of microbial inoculum adjusted to 5 × 10⁵ CFU/mL for bacteria and 1 × 10³ CFU/mL for fungi. Positive growth controls (medium with inoculum, no extract) and negative sterility controls (medium with extract, no inoculum) were included on each plate. Bacterial plates were incubated at 37 °C for 18–24 hours, while fungal plates were incubated at 35 °C for 24–48 hours. After incubation, 10 µL of resazurin solution (0.015 % w/v) was added to each well, and the plates were incubated for an additional 2 hours at 37 °C. A color change from blue (resazurin, oxidized) to pink (resorufin, reduced) indicated microbial growth. The MIC was defined as the lowest extract concentration that prevented visible growth, i.e., where no color change occurred.

The minimum microbicidal concentrations (MMC) were determined by subculturing 10 µL from each well that exhibited no visible growth onto fresh Mueller-Hinton agar (for bacteria) or Sabouraud dextrose agar (for fungi) plates. The plates were incubated under the same conditions as previously described. The MMC was defined as the lowest extract concentration that produced no microbial growth on the subculture plates, corresponding to a 99.9 % reduction of the initial inoculum. The nature of the antimicrobial effect was characterized using the Marmonier scale: a ratio of MMC/MIC (for bacteria) or MFC/MIC (for fungi) ≤ 4 indicated a cidal effect (bactericidal or fungicidal), whereas a ratio > 4 indicated a static effect (bacteriostatic or fungistatic). Gentamicin (for bacteria) and fluconazole (for fungi) were used as positive controls. All experiments were performed in triplicate, and results were expressed as the mode of the three replicates.

### 2.5 Statistical Analysis

All experiments were performed in triplicate, and results were expressed as the mode or mean ± standard deviation (SD), as appropriate. Qualitative phytochemical screening results were recorded as present (+) or absent (−). For quantitative phytochemical determinations, data were expressed as mean ± SD of three independent replicates. For antimicrobial assays, MIC and MBC/MFC values were determined as the mode of three replicates. Where applicable, differences between means were analyzed using one-way analysis of variance (ANOVA) followed by Tukey’s post hoc test for multiple comparisons. A p-value < 0.05 was considered statistically significant. All statistical analyses were performed using GraphPad Prism 8.0.

## 3. Results

### 3.1 Phytochemical Composition and Circadian Variation

Qualitative phytochemical screening of aqueous and ethanolic extracts from *Carica papaya* leaves and roots revealed the presence of several major classes of secondary metabolites, with variations according to harvesting time and extraction solvent. Alkaloids and saponins were detected in all aqueous extracts of both leaves and roots, irrespective of harvesting time. Phenolic compounds were present in all aqueous extracts except in roots harvested at 18:00, suggesting a possible time-dependent variation in their occurence. Flavonoids were absent from aqueous leaf extracts harvested at 06:00 and 18:00, as well as from aqueous root extracts harvested at 18:00, indicating variations in their detection across harvesting times and plant organs. In ethanolic extracts, coumarins and alkaloids were detected at all harvesting times. Flavonoids were absent only from ethanolic root extracts harvested at 18:00, consistent with the pattern observed in the aqueous extracts. Tannins and sterols were detected exclusively in ethanolic leaf extracts, whereas triterpenes were detected in most ethanolic root extracts, highlighting differences in the phytochemical profiles of the two plant organs.

Quantitative spectrophotometric analysis provided further insight into variations in secondary metabolite concentrations according to harvesting time. Regarding triterpenes, the highest concentration in ethanolic leaf extracts was recorded at 12:00, reaching 357.5 µg Li/mg MS, which was substantially higher than levels measured at the other harvesting time. In contrast, aqueous leaf extracts showed a progressive decrease in triterpene content from 00:00 (260.1 µg Li/mg MS) to 18:00 (120.5 µg Li/mg MS), suggesting a time-dependent decline in triterpene levels in this type of extract. In ethanolic root extracts, triterpene concentrations peaked at 00:00, reaching 150.5 µg Li/mg MS, suggesting that the harvesting at midnight may be particularly suitable for obtaining triterpene-rich root extracts.

**Figure 1.**
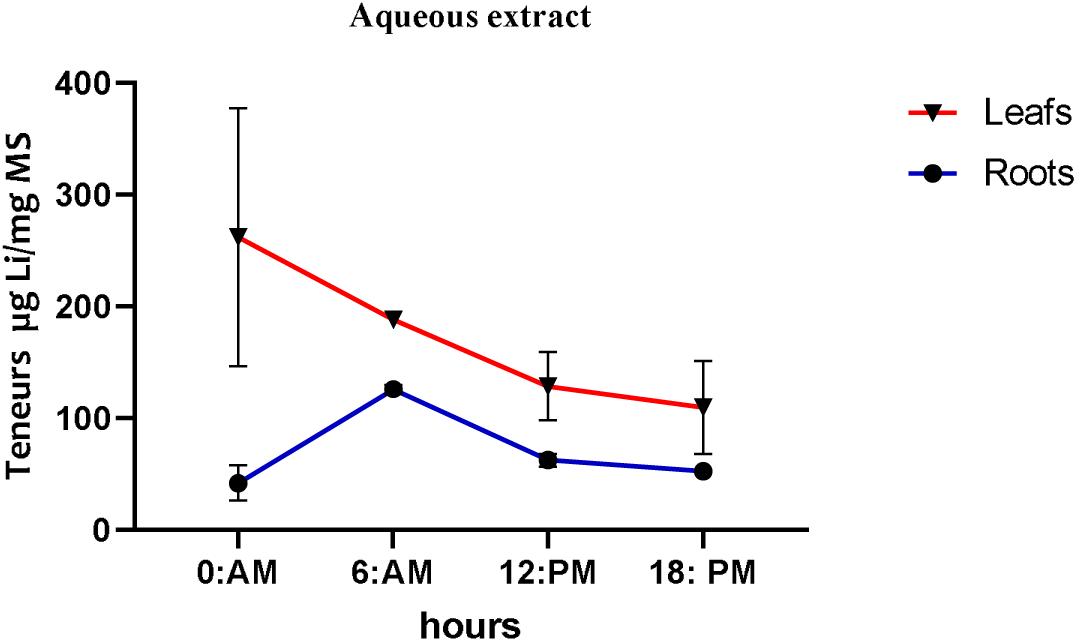
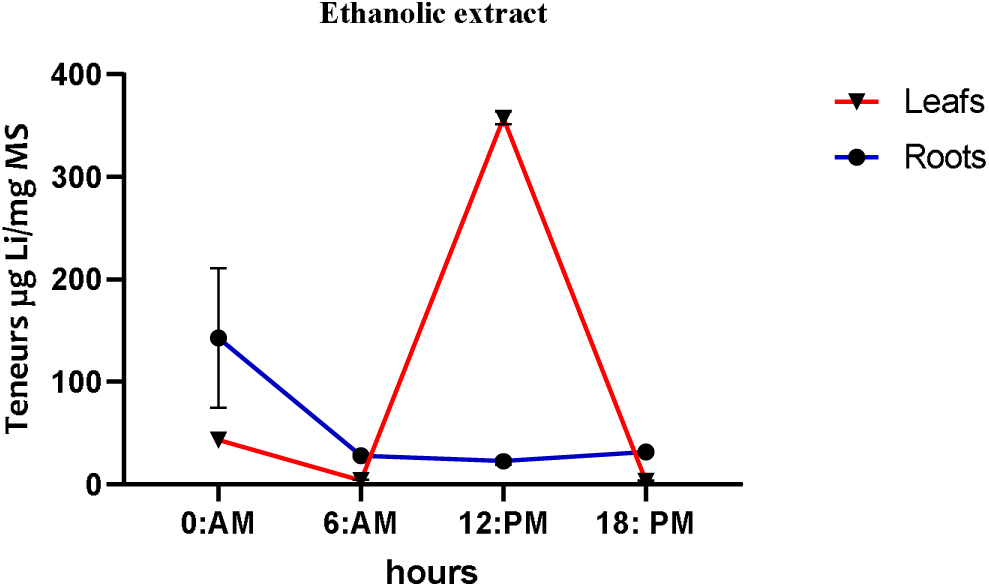
a: Total triterpene, b: Total triterpene.

Alkaloid concentrations also exhibited marked variations according to harvesting time. In ethanolic root extracts, the highest alkaloid content was recorded at 12:00, reaching 4200 µg EQ/mg MS, which was nearly twice the levels observed at other harvesting times. In aqueous root extracts, the highest alkaloid concentration was recorded at 06:00, reaching 3200 µg EQ/mg MS, suggesting that early-morning harvesting may be particularly suitable for obtaining alkaloid-rich aqueous root extracts.

**Figure 2.**
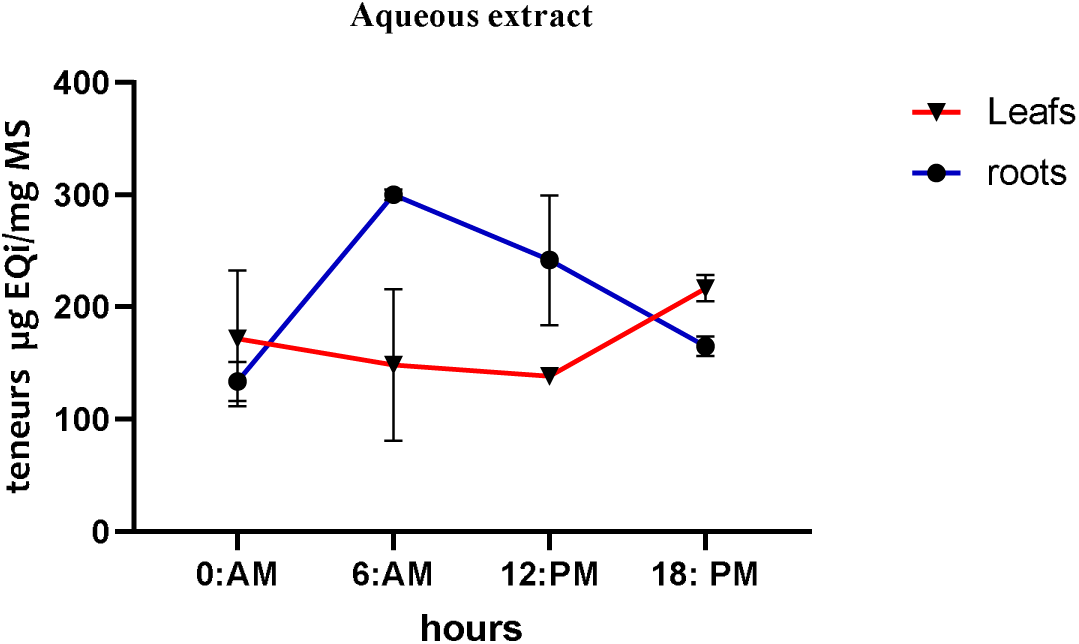
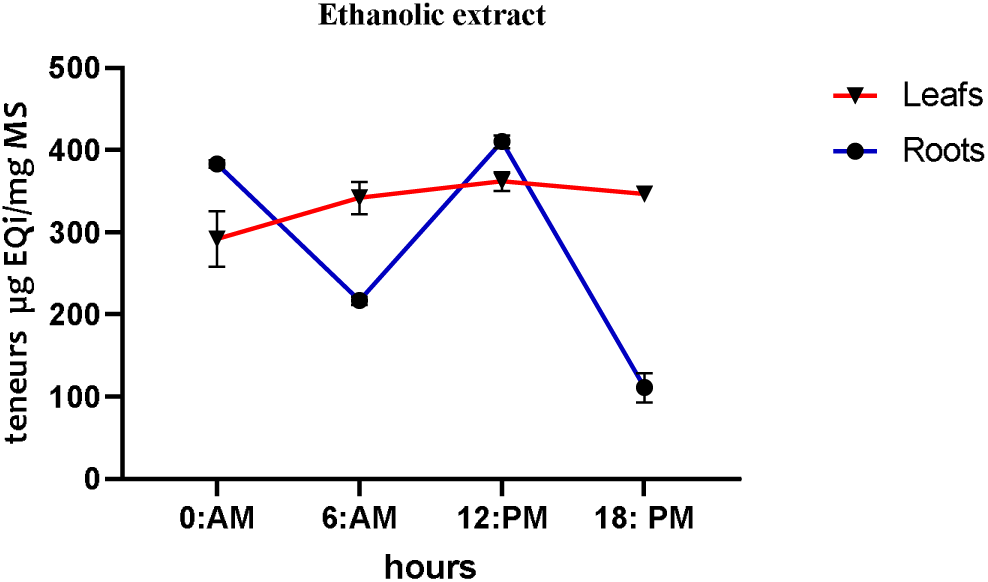
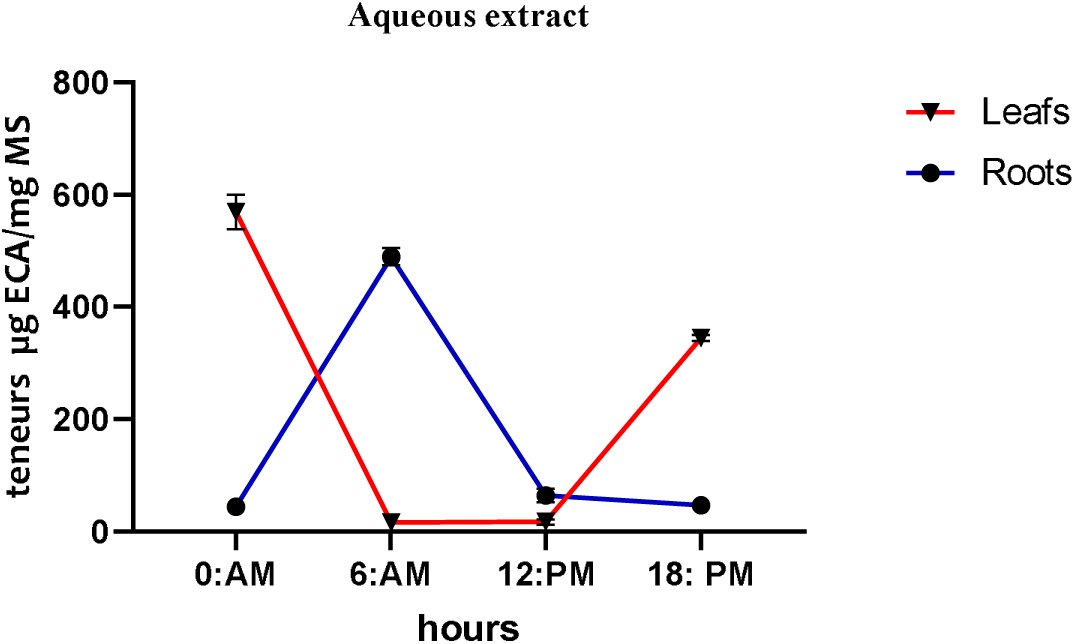
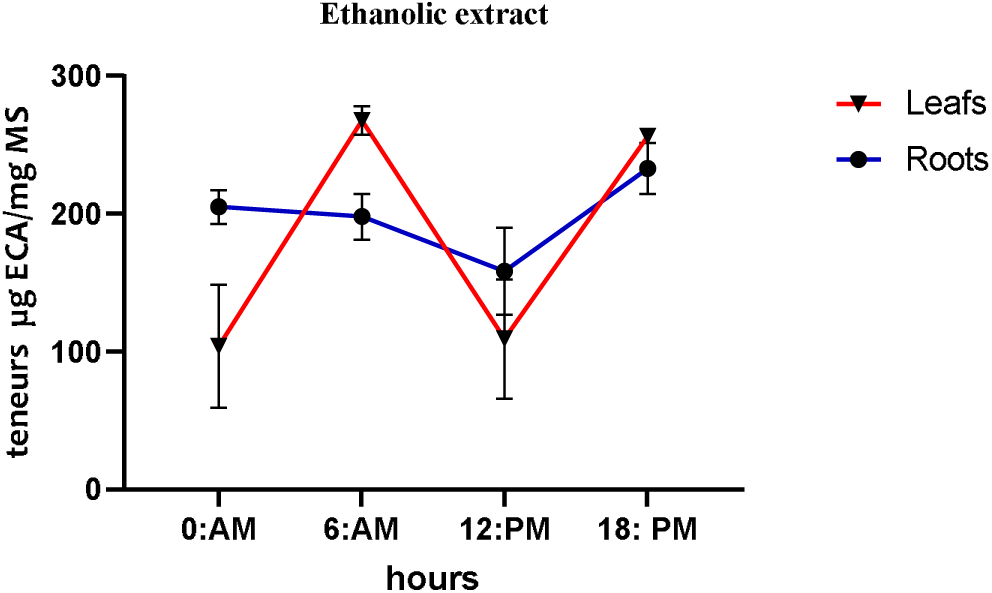
**a**: Total alkaloid concentration in aqueous extracts of *carica papaya,* A: Total polyphenol concentration of aqueous extracts of *carica papaya*, Total alkaloid concentration in the ethanolic extracts of *carica papaya,* B: Total polyphenol concentration of ethanolic extracts of *carica papaya*

Flavonoid content in aqueous root extracts was highest at 06:00, reaching 1400 µg EQ/mg MS, whereas in ethanolic root extracts, the maximum concentration was recorded at 12:00, at 500 µg EQ/mg MS. These differences between the two extraction solvents highlight the importance of considering both harvesting time and solvent selection when targeting specific classes of bioactive compounds.

**Figure 3.**
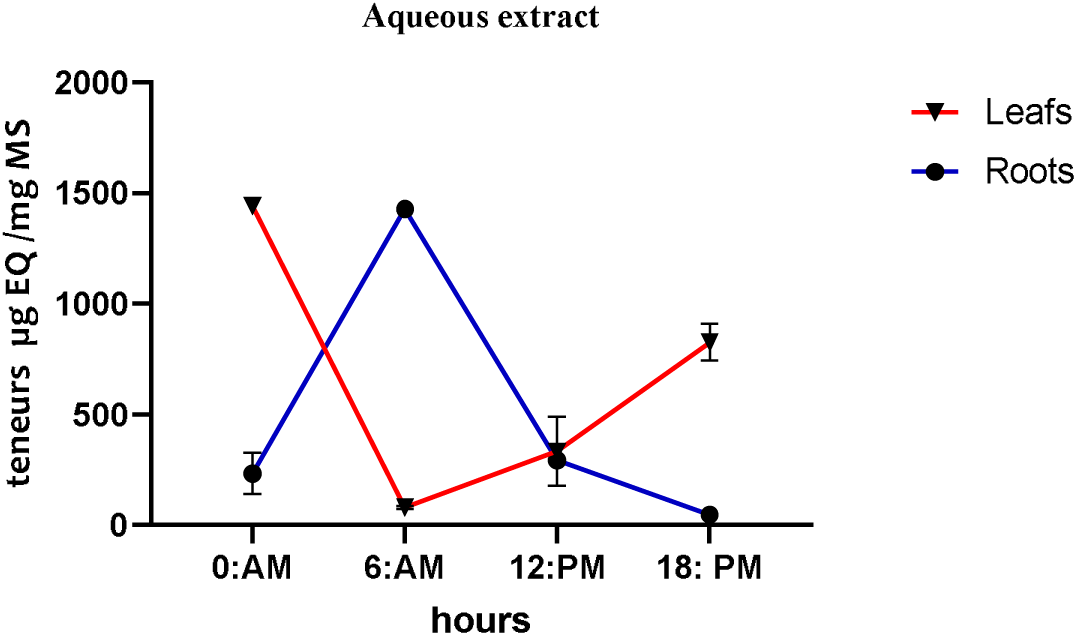
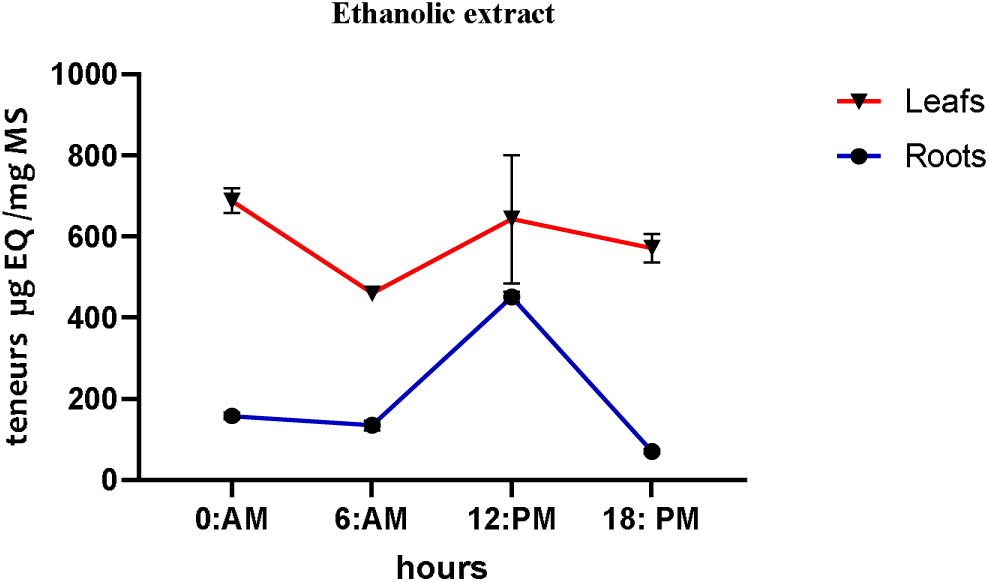
**a**: Total flavonoid concentration of aqueous extracts of *carica papaya*, b: Total flavonoid concentration of ethanolic extracts of *carica papaya*

Polyphenol concentrations in aqueous root extracts peaked at 06:00, reaching 500 µg EAG/mg MS, whereas in ethanolic leaf extracts, the highest polyphenol concentrations were recorded at both 06:00 and 18:00, with values of 300 µg EAG/mg MS.

Tannin content in aqueous leaf extracts was highest at 06:00, reaching 530 µg EAT/mg MS, suggesting that early-morning harvesting may be particularly favorable for obtaining tannin-rich leaf extracts. Overall, these quantitative findings demonstrate temporal variations in the concentrations of secondary metabolites in *Carica papaya,*, with specific harvesting times associated with higher levels of particular classes of compounds. These variations may reflect the influence of environmental and physiological factors, including light intensity and temperature, on plant metabolism. They may also have implications for the antimicrobial activity of the extracts, as differences in the concentrations and composition of bioactive compounds could contribute to variations in their activity against microbial pathogens.

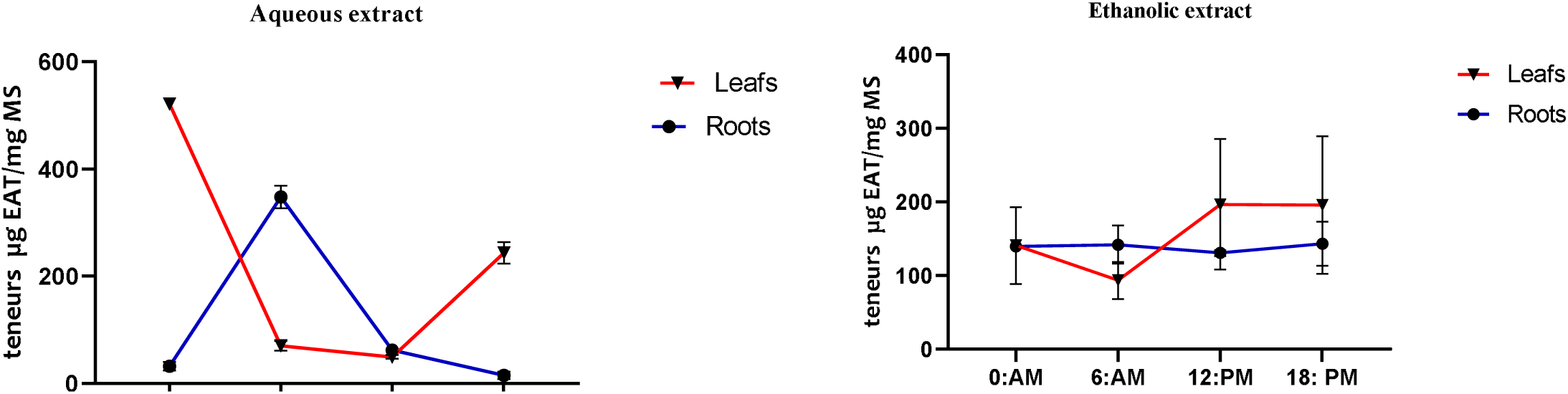

### 3.2 Antimicrobial Activity Against Bacterial and Fungal Pathogens

The antimicrobial activity of aqueous and ethanolic extracts from *Carica papaya* leaves and roots harvested at four different time points (00:00, 06:00, 12:00, and 18:00) was evaluated against a panel of four bacterial and two fungal pathogens. The results, expressed as minimum inhibitory concentrations (MICs µg/mL), are presented in Table 2. Overall, the data revealed variation in antimicrobial activity according to both harvesting time and extract type, with some extracts exhibiting activity comparable to that of the reference antimicrobial agents.

**Table 1:** Qualitative phytochemical profile of aqueous and ethanolic extracts from the leaves and roots of *Carica papaya*.

| Organs | Flavonoids | Phenols | Alcaloids | Coumarins | Sterols | Saponins | Triterpenes | Tannins |
|---|---|---|---|---|---|---|---|---|
| F1 | + | + | + | + | - | + | + | - |
| R1 | + | + | + | + | - | + | - | - |
| F2 | - | + | + | + | - | + | + | - |
| R2 | + | + | + | + | - | + | + | - |
| F3 | - | + | + | + | - | + | + | - |
| R3 | + | + | + | + | - | + | + | - |
| F4 | - | + | + | - | - | + | + | - |
| F5 | + | + | + | + | + | + | - | + |
| R5 | + | + | + | + | - | + | + | - |
| F6 | + | + | + | + | + | + | - | + |
| R6 | + | + | + | + | - | - | + | - |
| F7 | + | + | + | + | + | + | - | + |
| R7 | + | - | + | + | - | + | + | - |
| F8 | + | + | + | + | + | + | - | + |
| R8 | - | - | + | + | - | + | - | - |

Legend: F1, F2, F3, and F4 represent the aqueous extracts from *Carica papaya* leaves harvested at 00:00, 06:00, 12:00, and 18:00, respectively, and R1, R2, R3, and R4 represent the aqueous extracts from roots harvested at 00:00, 06:00, 12:00, and 18:00, respectively; F5, F6, F7, and F8 represent the ethanolic extracts from *Carica papaya* leaves harvested at 00:00, 06:00, 12:00, and 18:00, respectively, and R5, R6, R7, and R8 represent the ethanolic extracts from roots harvested at 00:00, 06:00, 12:00, and 18:00, respectively.

**Table 2.**
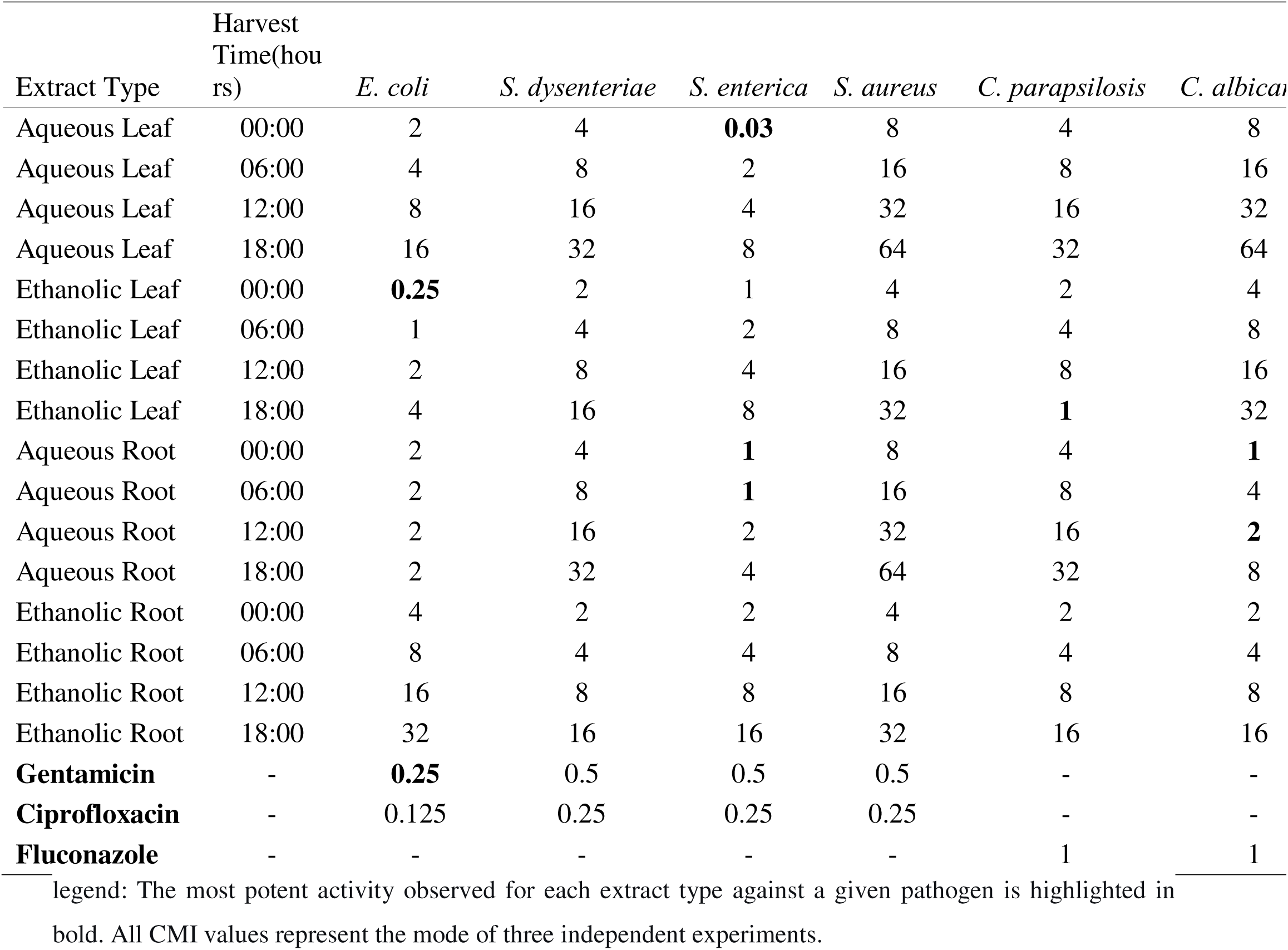
Minimum Inhibitory Concentrations (CMI, µg/mL) of *Carica papaya* Extracts Against Bacterial and Fungal Pathogens.

| Extract Type | Harvest Time(hours) | *E. coli* | *S. dysenteriae* | *S. enterica* | *S. aureus* | *C. parapsilosis* | *C. albica*[illegible] |
|---|---|---|---|---|---|---|---|
| Aqueous Leaf | 00:00 | 2 | 4 | **0.03** | 8 | 4 | 8 |
| Aqueous Leaf | 06:00 | 4 | 8 | 2 | 16 | 8 | 16 |
| Aqueous Leaf | 12:00 | 8 | 16 | 4 | 32 | 16 | 32 |
| Aqueous Leaf | 18:00 | 16 | 32 | 8 | 64 | 32 | 64 |
| Ethanolic Leaf | 00:00 | **0.25** | 2 | 1 | 4 | 2 | 4 |
| Ethanolic Leaf | 06:00 | 1 | 4 | 2 | 8 | 4 | 8 |
| Ethanolic Leaf | 12:00 | 2 | 8 | 4 | 16 | 8 | 16 |
| Ethanolic Leaf | 18:00 | 4 | 16 | 8 | 32 | **1** | 32 |
| Aqueous Root | 00:00 | 2 | 4 | **1** | 8 | 4 | **1** |
| Aqueous Root | 06:00 | 2 | 8 | **1** | 16 | 8 | 4 |
| Aqueous Root | 12:00 | 2 | 16 | 2 | 32 | 16 | **2** |
| Aqueous Root | 18:00 | 2 | 32 | 4 | 64 | 32 | 8 |
| Ethanolic Root | 00:00 | 4 | 2 | 2 | 4 | 2 | 2 |
| Ethanolic Root | 06:00 | 8 | 4 | 4 | 8 | 4 | 4 |
| Ethanolic Root | 12:00 | 16 | 8 | 8 | 16 | 8 | 8 |
| Ethanolic Root | 18:00 | 32 | 16 | 16 | 32 | 16 | 16 |
| **Gentamicin** | - | **0.25** | 0.5 | 0.5 | 0.5 | - | - |
| **Ciprofloxacin** | - | 0.125 | 0.25 | 0.25 | 0.25 | - | - |
| **Fluconazole** | - | - | - | - | - | 1 | 1 |

legend: The most potent activity observed for each extract type against a given pathogen is highlighted in bold. All CMI values represent the mode of three independent experiments.

**Table 3:** MBC/MIC Ratio of Various Aqueous Extracts of *Carica papaya*.

|  | Aqueous extract | SA | SD | SE | EC |
|---|---|---|---|---|---|
| MBC/MIC |  |  |  |  |  |
| Roots | Cp (00:00) | ND | ND | ≥2 | ≥1 |
|  | Cp (06:00) | ND | ND | ≥2 | ≥1 |
|  | Cp (12:00) | ND | ND | ND | ≥1 |
|  | Cp (18:00) | ND | ND | ≥1 | ≥1 |
| Leafs | Cp (00:00) | ND | ND | ≥1 | ND |
|  | Cp (06:00) | ND | ND | ≥1 | ND |
|  | Cp (12:00) | ND | ND | ≥1 | ND |
|  | Cp (18:00) | ND | ND | ≥64 | ND |

*Staphylococus aureus* (SA), *Shigella dysenteriae* (SD), *Salmonella enterica* (SE), *Escherichia coli* (EC).

**Table 4:** CMB/CMI ratio of various ethanolic extracts of Carica papaya.

|  | Ethanolic extract | SA | SD | SE | EC |
|---|---|---|---|---|---|
| MBC/MIC |  |  |  |  |  |
| Roots | Cp (00:00) | ND | ≥1 | ND | ND |
|  | Cp (06:00) | ND | ≥1 | ND | ND |
|  | Cp (12:00) | ND | ≥1 | ND | ND |
|  | Cp (18:00) | ND | ≥1 | ND | ND |
| leafs | Cp (00:00) | ND | ≥1 | ND | ≥8 |
|  | Cp (06:00) | ND | ≥1 | ND | ≥2 |
|  | Cp (12:00) | ND | ≥1 | ND | ≥2 |
|  | Cp (18:00) | ND | ≥4 | ND | ≥2 |

*Staphylococus aureus* (SA), *Shigella dysenteriae* (SD), *Salmonella enterica* (SE), *Escherichia coli* (EC).

**Table 5:**
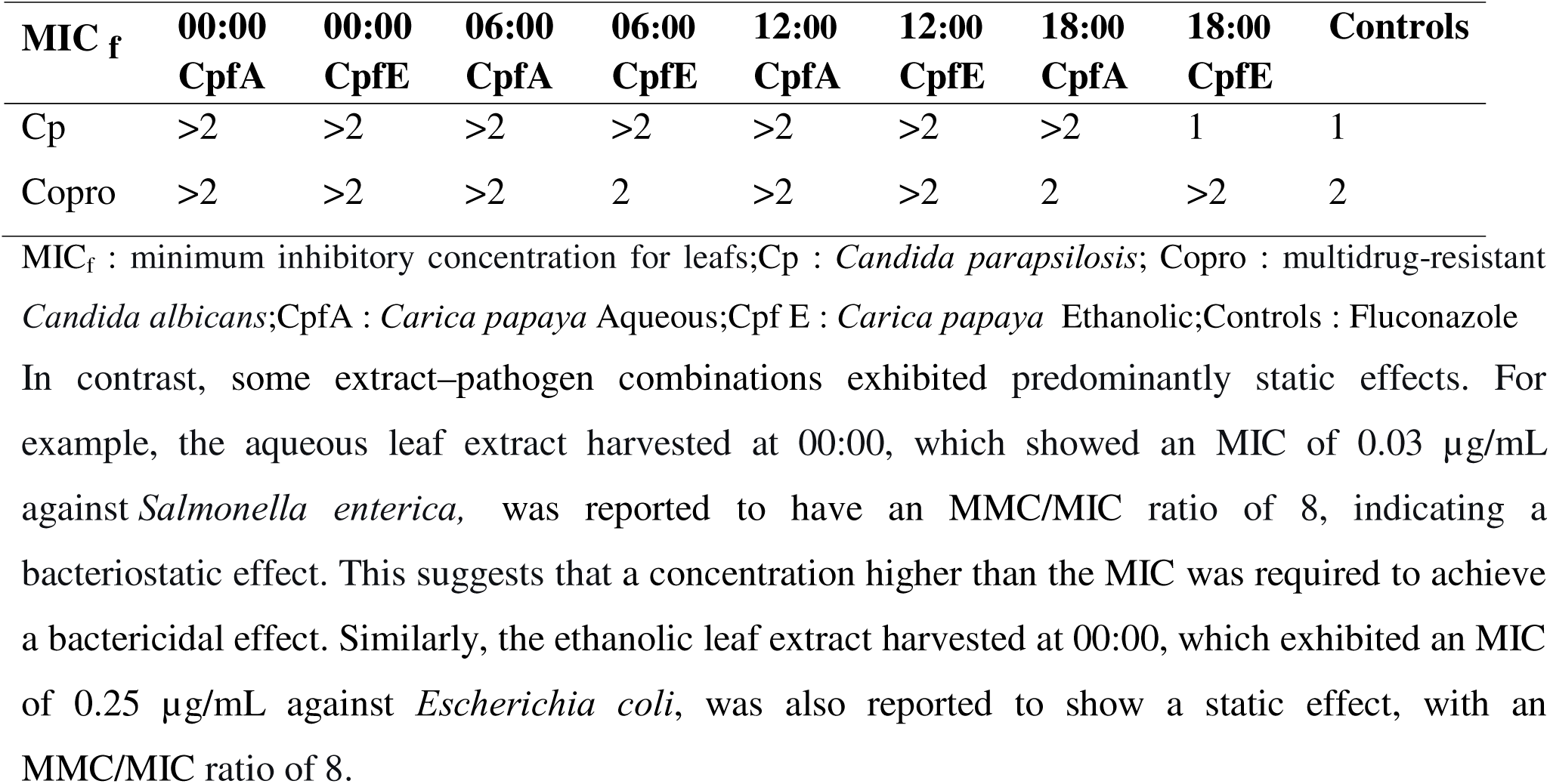
Antifungal activity of ethanolic and aqueous extracts from Carica papaya leaves against Copro and Cp.

| **MIC<sub>f</sub>** | **00:00 CpfA** | **00:00 CpfE** | **06:00 CpfA** | **06:00 CpfE** | **12:00 CpfA** | **12:00 CpfE** | **18:00 CpfA** | **18:00 CpfE** | **Controls** |
|---|---|---|---|---|---|---|---|---|---|
| Cp | >2 | >2 | >2 | >2 | >2 | >2 | >2 | 1 | 1 |
| Copro | >2 | >2 | >2 | 2 | >2 | >2 | 2 | >2 | 2 |

MIC<sub>f</sub> : minimum inhibitory concentration for leafs;Cp : *Candida parapsilosis*; Copro : multidrug-resistant *Candida albicans*;CpfA : *Carica papaya* Aqueous;Cpf E : *Carica papaya* Ethanolic;Controls : Fluconazole
In contrast, some extract–pathogen combinations exhibited predominantly static effects. For example, the aqueous leaf extract harvested at 00:00, which showed an MIC of 0.03 µg/mL against *Salmonella enterica,* was reported to have an MMC/MIC ratio of 8, indicating a bacteriostatic effect. This suggests that a concentration higher than the MIC was required to achieve a bactericidal effect. Similarly, the ethanolic leaf extract harvested at 00:00, which exhibited an MIC of 0.25 µg/mL against *Escherichia coli*, was also reported to show a static effect, with an MMC/MIC ratio of 8.

**Table 6:** Antifungal activity of ethanolic and aqueous extracts from *Carica papaya* roots against Copro and Cp.

| **CMI<sub>r</sub>** | **00:00 CprA** | **00:00 CprE** | **06:00 CprA** | **06:00 CprE** | **12:00 CprA** | **12:00 CprE** | **18:00 CprA** | **18:00 CprE** | **Controls** |
|---|---|---|---|---|---|---|---|---|---|
| Cp | >2 | >2 | 2 | >2 | >2 | 2 | >2 | 2 | 1 |
| Copro | 1 | >2 | 2 | >2 | 1 | >2 | >2 | >2 | 2 |

MIC r: minimum inhibitory concentration for roots
Cp: *Candida parapsilosis*
Copro: multidrug-resistant *Candida albicans*
CprA: *Carica papaya* Aqueous
CprE: *Carica papaya* Ethanolic
Controls: Fluconazole

The most notable finding was the strong activity of the aqueous leaf extract harvested at 00:00 against *Salmonella enterica*, with a MIC of 0.03 µg/mL. This value was lower than the MICs of the reference antibiotics gentamicin (0.5 µg/mL) and ciprofloxacin (0.25 µg/mL). Similarly, the ethanolic leaf extract harvested at 00:00 exhibit activity against *Escherichia coli*, with a MIC of 0.25 µg/mL, identical to that of gentamicin. These findings suggest that harvesting time may influence the antimicrobial activity of C. papaya leaf extracts.

Regarding the root extracts, the aqueous preparations harvested at 00:00 and 06:00 exhibited activity against *Salmonella enterica*, with an MIC of 1 µg/mL for both time points. All aqueous root extracts showed similar activity against *Escherichia coli,* with an MIC of 2 µg/mL, irrespective of harvesting time. This consistency suggests that the antimicrobial activity of aqueous root extracts *E. coli* was relatively stable across the harvesting times investigated.

The antifungal activity of the extracts was also noteworthy. Aqueous root extracts harvested at 00:00 and 12:00 exhibited strong activity against *Candida albicans*, with MICs of 1 µg/mL and 2 µg/mL, respectively. The MIC of the extract harvested at 00:00 was identical to that of the fluconazole control (1 µg/mL). Furthermore, the ethanolic leaf extract harvested at 18:00 exhibited strong activity against *Candida parapsilosis*, with a MIC of 1 µg/mL, corresponding to the fluconazole control. This finding is particularly noteworthy given the comparatively higher MIC values recorded for the other ethanolic leaf extracts against this fungal pathogen, suggesting a possible harvesting-time-dependent variation in antifungal activity.

In contrast, the extracts generally exhibited lower activity against *Shigella dysenteriae* and *Staphylococcus aureus*, with MIC values ranging from 2 to 64 µg/mL. The ethanolic root extracts harvested at 00:00 showed the highest activity against *S. dysenteriae* (MIC = 2 µg/mL), whereas the aqueous leaf extracts harvested at 00:00 exhibited the highest activity against *S. aureus* (MIC = 8 µg/mL). These MIC values were higher than those of the corresponding reference antibiotics, suggesting comparatively lower activity of the extracts against these bacterial pathogens under the experimental conditions investigated.

Overall, the antimicrobial activity of *C. papaya* extracts varied according to harvesting time, plant organ, and extraction solvent. The most favorable harvesting times identified from the MIC results were 00:00 for aqueous leaf extracts against *S. enterica* and ethanolic leaf extracts against *E. coli*, as well as 00:00 and 12:00 for aqueous root extracts against *C. albicans*. These findings indicate that harvesting time may be an important factor to consider when selecting plant materials for the preparation of antimicrobial extracts.

### 3.3 Nature of Antimicrobial Effect (Cidal vs. Static)

To further characterize the antimicrobial properties of the *Carica papaya* extracts, the nature of their effect, whether cidal (bactericidal or fungicidal) or static (bacteriostatic or fungistatic) was determined using the Marmonier scale. According to this classification, a ratio ≤ 4 indicates a cidal effect, whereas a ratio > 4 indicates a static effect (Essonkene et al., 2023). Minimum microbicidal concentrations (MMCs) were determined by subculturing samples from wells showing no visible microbial growth in the microdilution assay. The MMC/MIC ratios were then calculated for each extract-pathogen combination for which the relevant measurements were available.

The analysis indicated that the nature of the antimicrobial effect varied according to pathogen, plant organ, extraction solvent, and, in some cases, the harvesting time. Aqueous root extracts showed MMC/MIC ratios of ≥1 against *Escherichia coli* at all four harvesting times (00:00, 06:00, 12:00, and 18:00). These results indicate that the microbicidal concentrations were at least equal to the corresponding MIC values. However, because the reported ratios are expressed as lower bounds (≥1), their exact values cannot be established from the data presented.

Similarly, ethanolic root extracts showed MMC/MIC ratios of ≥1 against *Shigella dysenteriae* at all four harvesting times.

The MIC values for these extracts varied from 2 µg/mL at 00:00 to 16 µg/mL at 18:00. Nevertheless, the reported ratios do not allow the definitive classification of all these extract–pathogen combinations as cidal. The potential contribution of triterpenes to the observed antimicrobial activity may be investigated further, particularly in view of their detection in ethanolic root extracts and their previously reported effects on bacterial cell membranes (Catteau et al., 2018).

In contrast, some extract–pathogen combinations exhibited predominantly static effects. For example, the aqueous leaf extract harvested at 00:00, which showed an MIC of 0.03 µg/mL against *Salmonella enterica,* was reported to have an MMC/MIC ratio of 8, indicating a bacteriostatic effect. This suggests that a concentration higher than the MIC was required to achieve a bactericidal effect. Similarly, the ethanolic leaf extract harvested at 00:00, which exhibited an MIC of 0.25 µg/mL against *Escherichia coli*, was also reported to show a static effect, with an MMC/MIC ratio of 8.

Regarding antifungal activity, the aqueous root extracts at00:00 and 12:00, which exhibited MICs of 1 µg/mL and 2 µg/mL, respectively, against *Candida albicans,* were associated with MMC/MIC ratios of 8 and 4, respectively. According to the classification criterion adopted in this study, the ratio of 8 indicates a fungistatic effect, whereas a ratio of 4 corresponds to a cidal effect. The ethanolic leaf extract harvested at 18:00, which showed an MIC of 1 µg/mL against *Candida parapsilosis*, was also reported to exhibit a fungistatic effect, with an MMC/MIC ratio of 8.

Overall, the findings indicate that the antimicrobial effects of *C. papaya* extracts may be either cidal or static, depending on the extract–pathogen combination. The identification of combinations with potentially cidal activity, particularly aqueous root extracts against *E. coli* and ethanolic root extracts against *S. dysenteriae*, warrants further investigation once the exact MMC/MIC ratios have been established.

## 4. Discussion

The findings of this study provide valuable insights into the time-of-day-dependent variation in the phytochemical composition and antimicrobial activity of *Carica papaya* extracts, with potential implications for medicinal plant research and ethnopharmacological practices. The observed differences in antimicrobial potency among extracts harvested at 00:00, 06:00, 12:00, and 18:00 suggest that harvesting time may be an important factor influencing the biological properties of medicinal plants. Indeed, the accumulation of secondary metabolites in medicinal and aromatic plants may vary according to environmental conditions, plant physiology, and harvesting time, emphasizing the importance of identifying optimal harvesting periods for specific phytochemical targets (Hazrati et al., 2024). However, although these variations are consistent with temporal changes in plant metabolism, further investigations are required to establish whether they are driven by an endogenous circadian mechanism. Importantly, the relationship between harvesting time, phytochemical composition, and antimicrobial activity appears to be complex and may depend on the plant organ, extraction solvent, and target microorganism.

The phytochemical analyses revealed substantial variations in the concentrations of secondary metabolite classes across harvesting times, providing a potential chemical basis for the observed differences in antimicrobial activity. Among the ethanolic leaf extracts, triterpene concentrations reached their maximum at 12:00, whereas the highest antimicrobial activity against *Escherichia coli* and *Salmonella enterica* was generally observed in extracts harvested at 00:00. This discrepancy suggests that the antimicrobial potency of these extracts cannot be attributed exclusively to their total triterpene content. Terpenoids and polyphenols are recognized for their antimicrobial properties, which may involve membrane disruption and interference with microbial cellular functions; however, their activity depends on their chemical structures and interactions with other constituents (Cowan, 1999; Álvarez-Martínez et al., 2021). Other phytochemical constituents, including alkaloids, flavonoids, polyphenols, and potentially unidentified metabolites, may therefore contribute to the observed effects. Furthermore, synergistic, additive, or antagonistic interactions among constituents may influence the overall antimicrobial activity of crude extracts (Vaou et al., 2022). These observations highlight the importance of considering the phytochemical profile as a whole rather than relying on the concentration of a single metabolite class to explain biological activity.

A similar pattern was observed in the aqueous leaf extracts. Although tannin concentrations were highest at 06:00, the extract harvested at 00:00 exhibited the strongest activity against *S. enterica*, with a reported MIC of 0.03 µg/mL. This result indicates that the antimicrobial activity of aqueous leaf extracts may be associated with phytochemical characteristics that are not adequately represented by the quantified tannin concentrations alone. Tannins may exert antimicrobial effects through protein binding, enzyme inhibition, interactions with microbial cell walls, and interference with essential microbial processes (Cowan, 1999). Nevertheless, the exceptionally low MIC reported for this extract warrants particular attention and should be verified against the original experimental data, dilution series, and concentration units. If confirmed, this finding would represent a particularly interesting observation requiring further investigation. The differences in antimicrobial activity observed among aqueous and ethanolic extracts also suggest that solvent polarity may influence the extraction of compounds responsible for antimicrobial effects, as well as their relative abundance and interactions within crude extracts. The antimicrobial potential of *C. papaya* leaves has previously been associated with their phytochemical richness, including phenolic compounds and flavonoids (Choudhary et al., 2025).

The results obtained with root extracts further illustrate the complexity of the relationship between phytochemical composition and antimicrobial activity. The ethanolic root extracts exhibited their highest alkaloid concentrations at 12:00, whereas their strongest antibacterial activity against *E. coli, Shigella dysenteriae*, and *S. enterica* was generally associated with earlier harvesting times. This apparent mismatch suggests that the antimicrobial effects of these extracts may involve several phytochemical classes or compounds whose concentrations do not necessarily follow the same temporal pattern as total alkaloids. Alkaloids constitute a chemically diverse group of natural products with potential antimicrobial properties, and their mechanisms of action may involve interactions with microbial membranes, enzymes, or nucleic acids, depending on their molecular structures (Cowan, 1999; Kopel et al., 2022). In contrast, the aqueous root extracts displayed maximum flavonoid and polyphenol concentrations at 06:00, while their strongest antifungal activity against *Candida albicans* was observed in the extract harvested at 00:00. Flavonoids have been reported to exert antimicrobial effects through several mechanisms, including membrane perturbation, inhibition of microbial enzymes, and interference with cellular processes (Górniak et al., 2019). These findings reinforce the hypothesis that antimicrobial activity results from the combined contribution of multiple chemical constituents rather than from the abundance of a single measured phytochemical class.

The antifungal findings also provide an interesting perspective on the potential influence of harvesting time on the biological properties of *C. papaya*. The aqueous root extract harvested at 00:00 exhibited an MIC of 1 µg/mL against *C. albicans*, while the extract harvested at 12:00 showed an MIC of 2 µg/mL. Similarly, the ethanolic leaf extract harvested at 18:00 exhibited an MIC of 1 µg/mL against *Candida parapsilosis*. These observations indicate that the antimicrobial properties of *C. papaya* may vary considerably according to both harvesting time and plant organ. However, the similarity between the MIC values of selected extracts and those of fluconazole should be interpreted cautiously. Comparable MIC values under the experimental conditions do not establish equivalent pharmacological efficacy, safety, or therapeutic potential. Indeed, the translation of phytochemical antimicrobial activity into clinical applications remains dependent on additional evidence regarding pharmacological properties, toxicity, and efficacy in appropriate biological models (Kopel et al., 2022). Nevertheless, these results identify specific extracts and harvesting times that deserve further investigation, particularly in the context of antifungal drug discovery.

The observed temporal variations in secondary metabolite concentrations may also be considered within the broader framework of plant chronobiology. Plant circadian clocks regulate numerous physiological and metabolic processes, and several secondary metabolite biosynthetic pathways exhibit temporal patterns of expression that may contribute to plant adaptation and defense (Pérez-Llorca & Müller, 2024; Greenham & McClung, 2015). The temporal variations observed in triterpenes, alkaloids, flavonoids, polyphenols, and tannins in *C. papaya* may therefore reflect changes in metabolic activity associated with environmental and physiological conditions throughout the day. However, the differences between the temporal maxima of phytochemical concentrations and antimicrobial activity suggest that the relationship between plant metabolism and antimicrobial defense is not necessarily straightforward. The present findings provide evidence of time-of-day-dependent variation in phytochemical composition and antimicrobial properties, but they do not establish a direct regulatory effect of the circadian clock on the biosynthesis of antimicrobial compounds. Future investigations incorporating repeated sampling over several days under controlled environmental conditions, together with molecular analyses of clock-associated genes and biosynthetic pathways, would be necessary to clarify the mechanisms underlying these variations.

From an ethnopharmacological perspective, the results suggest that harvesting time could be an important consideration in the preparation and standardization of *C. papaya*-based traditional remedies. The identification of extracts exhibiting comparatively strong antimicrobial activity at particular harvesting times provides a preliminary scientific basis for investigating whether time-optimized harvesting strategies could improve the consistency and biological activity of medicinal plant preparations. Previous studies have emphasized that harvesting time can influence the quantity and quality of secondary metabolites in medicinal plants, with implications for phytochemical standardization and quality control (Ekoune et al., 2025; Fokou et al., 2026; Hazrati et al., 2024). For instance, the aqueous leaf extract harvested at 00:00 showed particularly strong activity against *S. enterica*, whereas the aqueous root extract harvested at 00:00 exhibited notable activity against *C. albicans*. Such findings may contribute to the scientific evaluation of traditional harvesting practices and support the development of standardized plant-based preparations. However, these observations should not yet be translated into recommendations for treating salmonellosis, candidiasis, or other infectious diseases. Additional studies addressing toxicity, pharmacokinetics, bioavailability, and *in vivo* efficacy are required before any therapeutic application can be considered (Kopel et al., 2022).

Several limitations should be acknowledged when interpreting these findings. First, the plant material was collected from a single geographical area in the Littoral Region of Cameroon between August 2024 and January 2025. Consequently, the observed phytochemical and antimicrobial variations may be influenced by environmental conditions, including soil composition, rainfall, temperature, and other ecological factors, which are known to affect secondary metabolite accumulation in medicinal plants (Yang et al., 2018; Hazrati et al., 2024). These factors may limit the generalizability of the findings to other geographical locations, seasons, or environmental conditions. Second, the qualitative phytochemical screening was based on conventional colorimetric methods, which may be affected by interference from other extract constituents and may produce false-positive or false-negative results (Nastasi, 2025). Although the quantitative spectrophotometric analyses provided estimates of the concentrations of different phytochemical classes, these measurements were performed on crude extracts and do not identify the individual molecules responsible for the observed antimicrobial effects. Therefore, the contribution of specific compounds, as well as possible synergistic or antagonistic interactions among them, remains to be established (Vaou et al., 2022).

Furthermore, the antimicrobial assays were performed *in vitro*, and the observed activity cannot be directly extrapolated to clinical efficacy. Factors such as absorption, distribution, metabolism, bioavailability, host immune responses, and potential toxicity may substantially influence the therapeutic performance of plant-derived compounds *in vivo*. The translation of *in vitro* phytochemical antimicrobial activity into clinical applications remains a major challenge, and additional pharmacological and clinical evidence is required (Kopel et al., 2022). The comparison of MIC values with those of conventional antimicrobial agents should therefore be regarded as an experimental reference rather than evidence of therapeutic equivalence. In addition, the determination of minimum microbicidal concentrations provides complementary information on antimicrobial effects, but the interpretation of MIC/MMC ratios should remain consistent with the classification criteria applied in this study.

Future investigations should combine more comprehensive chemical characterization, particularly using chromatographic and mass spectrometric techniques, with bioassay-guided fractionation to identify the compounds responsible for the observed antimicrobial effects. Statistical analyses examining associations between individual phytochemical concentrations and antimicrobial endpoints would also help clarify whether particular metabolite classes contribute significantly to the activity of specific extracts. Furthermore, studies involving repeated sampling across multiple days, different seasons, and distinct geographical locations would be essential to distinguish genuine circadian regulation from environmentally induced or short-term temporal variation. Finally, toxicity studies and appropriate *in vivo* antimicrobial models would be necessary to assess the safety and therapeutic relevance of the most promising extracts.

Overall, this study demonstrates that the phytochemical composition and antimicrobial activity of *C. papaya* extracts vary according to harvesting time, plant organ, extraction solvent, and target microorganism. The observed temporal differences in metabolite concentrations provide a plausible chemical context for the variation in antimicrobial potency, although the relationship between individual phytochemical classes and biological activity remains complex and requires further investigation. These findings support the importance of considering harvesting time as a potential parameter in medicinal plant research and extract standardization, while providing a foundation for future studies aimed at identifying bioactive compounds and elucidating the mechanisms underlying their antimicrobial effects

## 5. Conclusion

This study demonstrates that the phytochemical composition and antimicrobial of *Carica papaya* varied according to harvesting time, plant organ, and extraction solvent. Time-dependent variations in secondary metabolite concentrations were accompanied by differences in antimicrobial potency. Midnight (00:00) harvesting was particularly favorable for the antibacterial activity of leaf extracts against *Salmonella enterica* and *Escherichia coli*, whereas aqueous root extracts harvested at midnight and noon (12:00) exhibited notable activity against *Candida albicans*. Selected root extracts also demonstrated microbicidal effects against *E. coli* and *Shigella dysenteriae*. These findings highlight harvesting time as a relevant parameter for optimizing and standardizing C. papaya-based preparations. However, the contribution of individual phytochemical classes to the observed antimicrobial effects remains to be established. Further chemical characterization, bioassay-guided fractionation, and in vivo investigations are needed to identify the active constituents and evaluate their pharmacological potential.

## Authors’ Contributions

Conceptualization: DEP; methodology: HJB, TTPN; investigation: DEP; data curation: NWP, SSM; formal analysis: TDAK; writing original draft: TDAK, DEP; writing review and editing: MTJE, LLG, HJB, TDAK; supervision: LLG. All authors should review and approve this allocation and confirm that all authors meet the journal’s authorship criteria.

## Data Availability Statement

The datasets generated or analyzed during this study are not publicly available. However, they may be obtained from the corresponding author upon a reasoned request, via private email. The corresponding author will provide access to phytochemical measurements, antimicrobial results (MIC, MBC, MLC), and the numerical data supporting the tables and figures, should publishers or reviewers request them.

## Ethical Approval Statement

This study did not require ethical approval. It involved only in vitro analyses of plant extracts and microbial reference strains; no human participants and no live vertebrate animals were involved. The plant material was botanically identified and authenticated at the National Herbarium, under voucher specimen number HNC/37852.

